# SARS-CoV-2 non-structural protein 1 (Nsp1) preferentially inhibits translation of slow-to-scan human mRNAs with antiviral roles

**DOI:** 10.64898/2026.12.15.774334

**Authors:** Danni Jin, Shravani Balaji, Zhe Zhao, Kyrillos Abdallah, Craig B. Wilen, Yong Xiong, Wendy V. Gilbert

## Abstract

Viruses modulate host translation machinery to counteract cellular immune responses and maintain viral protein synthesis. We investigated specificity of translational control by SARS-CoV-2 non-structural protein 1 (Nsp1), a major virulence factor that inhibits protein synthesis in infected cells. We used direct analysis of ribosome targeting (DART) to measure Nsp1-dependent changes in the translation initiation efficiency of more than 30,000 human 5′ UTRs in translationally active human cell extracts. We found Nsp1 selectively inhibits translation of a subset of human 5′ UTRs enriched in immune-regulatory functions. Mechanistically, sensitivity to Nsp1 is strikingly correlated with host 5′ UTR length and UTRs shorter than 50 nucleotides are insensitive. Results from a high-throughput scanning assay relate Nsp1 sensitivity and UTR length to scanning time. Our results demonstrate a remarkably specific host translational repression and implicate a scanning-dependent mechanism of translation inhibition by Nsp1 on selected human mRNAs.

**HIGHLIGHTS:**

- Nsp1 selectively inhibits initiation of 5′ UTRs with immune-regulatory functions.
- 5′ proximal nucleotide composition, but not folding, predicts Nsp1 sensitivity.
- Short UTRs (< 50 nt) are insensitive to Nsp1.
- Slow-to-scan 5′ UTRs display higher sensitivity to Nsp1 translation repression.

## INTRODUCTION

Translation initiation is a rate-limiting step in eukaryote protein synthesis. Dysregulation of translation initiation often occurs in conjunction with human diseases, including viral infection^1,2^. Severe acute respiratory syndrome coronavirus 2 (SARS-CoV-2) is a notable example of a virus that directly alters host protein synthesis by interfering with translational machinery through a viral gene product. SARS-CoV-2 non-structural protein 1 (Nsp1) is a 20-kD protein product of the N-terminus of the first viral open reading frame ORF1a and has important functions in inhibiting host gene expression in infected cells^3^. The N-terminal domain of Nsp1 directly interacts with the 40S small ribosomal subunit, resulting in insertion of the C-terminal helix-turn-helix motif into the mRNA entry channel thus creating a steric hindrance for mRNA-ribosome interaction during translation initiation^4–7^. Indeed, a dynamic competition between Nsp1 and mRNA for ribosome association has been observed in a single molecule study^8^. Despite direct interference by Nsp1 with the host translation machinery, RNA features in the 5′ untranslated region (5′ UTR) of viral mRNAs confer resistance to Nsp1’s inhibitory effects. The 5′ proximal stem-loop 1 region of viral UTRs are both necessary and sufficient to rescue protein production in the presence of Nsp1^9–11^. Escape of Nsp1 repression can also be achieved by engineered transcripts containing optimized artificial 5′ UTR sequences^12^. This raises the possibility that Nsp1-mediated translation control discriminates 5′ UTR sequences across the host transcriptome.

In addition to sterically occluding the mRNA entry channel, ribosome-associated Nsp1 can induce mRNA cleavage as an independent endonuclease and subsequent mRNA degradation by cellular exonucleases such as Xrn1^13–16^. Nsp1 mediated translation inhibition and RNA cleavage is featured in SARS-CoV-2 and other beta-coronavirus species including SARS-CoV and Middle East respiratory syndrome coronavirus (MERS-CoV)^17–19^. In addition, SARS-CoV-2 Nsp1 has been reported to interact with cellular mRNA nuclear export receptor heterodimer NXF1-NXT1, inhibiting mRNA nuclear export and thereby preventing mRNAs from accessing the ribosome^20^. It has been suspected that Nsp1’s translation repression and mRNA cleavage activities are decoupled, as therapeutically targeting Nsp1 C-terminal domain does not alter mRNA degradation^21^, and a cleavage-deficient mutant retains the ability to inhibit translation while, in contrast, a mutant that abolishes ribosome binding nullifies cleavage activity^13^. Due to the versatility of Nsp1 in repressing host gene expression, the overall outcome of generally reduced protein synthesis levels in Nsp1-expressing cells and coronavirus-infected cells are likely a combined effect of multiple functions of Nsp1. The relative contribution of translational repression and mRNA cleavage to the overall protein production outcome warrants further investigation, and it remains unknown whether silenced mRNAs in infected cells are achieved through all mechanisms.

Nsp1 is a prominent factor in beta-coronaviruses’ strategy against host immune response^4,22,23^. In comparison to other respiratory RNA viruses, SARS-CoV-2 infection poorly induces host cell type I interferon (IFN-I) response^24,25^. Nsp1’s interaction with host ribosomes is important for efficient viral infection of IFN-competent cells, as viruses encoding a ribosome-binding defective Nsp1 mutant exhibit attenuated infection^22^. In contrast, Nsp1-deficient virus can successfully infect cells lacking IFN signaling^22^. Nsp1, together with a few other viral proteins, antagonizes IFN-I induction and signaling^26^. Extensive evidence suggests that Nsp1’s translation inhibition effect plays a major role in immune suppression. Translation of immune response genes, including IFN-beta, IFN-gamma1, and IL-8, are downregulated in viral-infected cells expressing Nsp1 despite unaffected transcript levels^4^. SARS-CoV/SARS-CoV-2 infection and expression of Nsp1, but not the ribosome-binding defective mutant, suppress IFN signaling^19,27^. These findings show a functional importance of Nsp1 in immune suppression, which is potentially achievable by transcript-specific translational control that warrants systematic characterization.

In this study, we characterized whether SARS-CoV-2 Nsp1 inhibits host translation initiation in a 5′ UTR-specific manner by applying a high-throughput translation initiation assay in human cell-free extract supplemented with Nsp1. Notably, we observed that Nsp1 specifically reduces ribosome recruitment for approximately 10% of human 5′ UTRs, which are enriched for immune regulatory functions. We establish a correlation between Nsp1 sensitivity and 5′ UTR length, rather than propensity for RNA secondary structures that mimic the 5′ proximal stem-loop 1 region of viral UTRs. We further screened human 5′ UTRs for scanning efficiency and observed that Nsp1-sensitive 5′ UTRs are generally slow at scanning. Our results implicate a scanning-dependent mode of action of Nsp1 mediated inhibition of translation initiation.

## RESULTS

### Adaptation of DART to directly measure translational response of human 5′ UTRs to Nsp1

The 5′ UTR regions in eukaryotic mRNAs provide a platform for regulation of translation initiation in a transcript-specific manner. Sequence variation in 5′ UTRs can lead to more than 1000-fold differences in protein synthesis output^28–30^. Features in the 5′ UTR, including sequence contexts around the start codon^31^, RNA secondary structures^32,33^, nucleotide modifications^34^ and non-canonical start codons^35,36^, allow fine-tuned translational regulation upon alterations of the cellular environment such as viral infection^37^. Given that expression of Nsp1 only partially inhibits protein synthesis in human cells^38^, we set out to assess differential sensitivity of human 5′ UTRs to translational repression by SARS-CoV-2 Nsp1. We employed a cell-free translation system for precise control of translation conditions with and without Nsp1.

To achieve physiologically relevant evaluation of translation initiation control by Nsp1, we first determined a suitable concentration of purified recombinant Nsp1 protein to be used to supplement the cell-free lysate for high-throughput translation studies. In vitro translation assays were performed with Luciferase reporter mRNAs with either host (β-globin) or full-length SARS-CoV-2 5′ UTRs, in the presence of various concentrations of Nsp1. With approximately 32 nM Nsp1, we observed a 2-fold reduction of translation of the β-globin reporter mRNA and minimal translation inhibition of SARS-CoV-2 mRNA (**Figure S1A**). To assess cellular Nsp1 concentration in SARS-CoV-2 infected cells, we infected Huh7.5 cells with SARS-CoV-2 and performed Western blots on infected cell lysates in direct comparison with HeLa extract supplemented with various concentrations of Nsp1. Samples were also blotted for the small ribosomal subunit protein RPS6 to estimate relative amounts of Nsp1 and ribosomes in infected cells compared to cell-free extracts supplemented with Nsp1. Supplementation of HeLa lysates with 4 nM Nsp1 mimicked Nsp1 levels 24 hours post infection with M.O.I of 2 (**Figure S1B**, lanes 5 and 7). For improved infection efficiency, we performed a similar experiment with engineered A549 cells expressing ACE2 receptor and TMPRSS2 protease (**Figure S1C**). For all infected conditions in this highly susceptible cell line, Nsp1 level was above the highest supplemented concentration (256 nM). Cytopathic effect was observed for 24-hour post infection samples, which explains the reduced levels of RPS6 and Nsp1 at late timepoints (**Figure S1C**, lanes 4 and 5). Given that 32 nM Nsp1 occurs in non-extreme cases of infection of cultured cells and demonstrates discrimination on host and viral 5′ UTR in translation inhibition, we proceeded with measuring translation selectivity with 32 nM Nsp1.

Transcript-selective translational repression by Nsp1 has been previously characterized by ribosome profiling in cells expressing Nsp1^39^ and cells infected with SARS-CoV-2^40^, and 5′ UTR sequence features associated with preferential translation in the presence of Nsp1 were reported^39^. However, the ribosome profiling approach is not sensitive to isoform level differences and translation initiation-specific effects of 5′ UTRs are potentially eclipsed by effects of Nsp1 on mRNA stability or export. We previously developed <u>d</u>irect <u>a</u>nalysis of ribosome targeting (DART) as a high-throughput assay to quantify ribosome recruitment activity of defined 5′ UTR sequences in cell-free extracts^41^. DART allows systematic mutagenesis on endogenous UTR sequences and has revealed translational effects of RNA sequence motifs and nucleotide modifications^29,30^. By using biochemically tractable cell-free lysates and short reaction times (30 min), we reasoned that DART would enable detection of the direct effects of a single protein factor on translation initiation.

For this study, we adapted DART to include purified recombinant SARS-CoV-2 Nsp1 in our cell-free extracts (**Figure 1A**). An RNA pool was in vitro transcribed from a previously described synthetic DNA oligonucleotide library^30^, which contains DNA fragments with annotated human 5′ UTR sequences from approximately 30,000 expressed mRNA transcripts followed by at least 27 nucleotides (nt) of coding sequence. In vitro translation reactions were performed by incubating the RNA pool with HeLa cytoplasmic extract, cycloheximide to prevent ribosome runoff, and Nsp1 protein. Ribosome-bound (80S) fractions were collected through sucrose gradient fractionation and used for Illumina sequencing library preparation. To measure RNA stability, sequencing libraries were also prepared from translation reactions without fractionation. A 300-nt control oligonucleotide pool was spiked into the samples prior to RNA purification to allow quantification of absolute changes across experimental conditions. Ribosome recruitment scores (RRS) and RNA stability scores were determined for all 5′ UTRs as relative abundance in the 80S fraction compared to in vitro transcribed RNA control (Supplementary Table S1). We reproducibly quantified ribosome recruitment and RNA stability in the presence and absence of Nsp1 (**Figure 1B** and **1C**).

**Figure 1.**
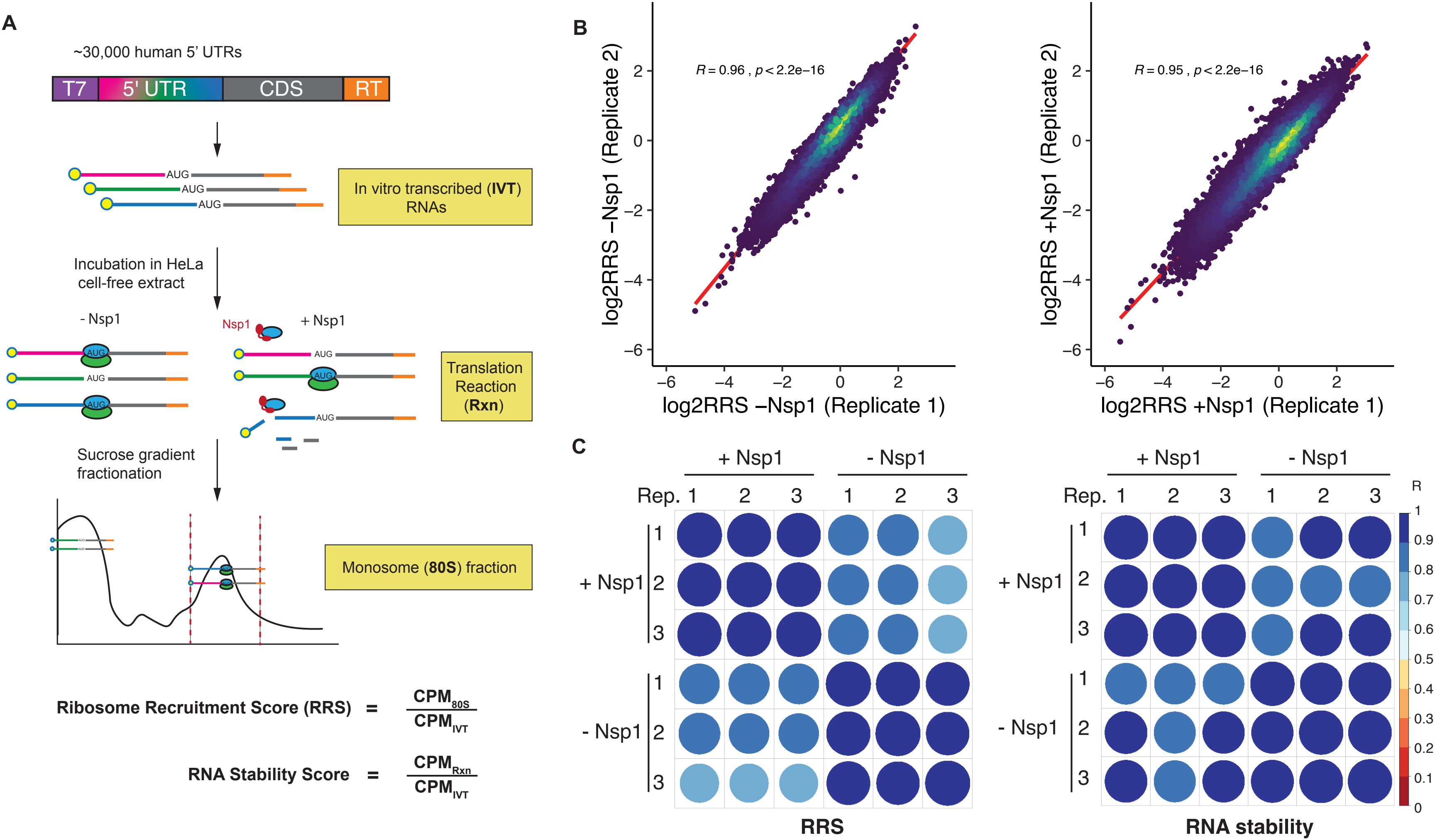
Direct analysis of ribosome targeting (DART) reproducibly captures translation initiation efficiency and RNA stability in the presence of Nsp1. (A). Schematic workflow of DART experiment and data processing in a cell-free system supplemented with purified recombinant SARS-CoV-2 Nsp1 protein. Ribosome recruitment scores and RNA stability scores are calculated from sequencing results. CPM = counts per million. (B). Ribosome recruitment scores (RRS) are reproducibly measured in conditions with or without 32 nM Nsp1. (C). Inter-sample correlation matrices for RRS (left) and RNA stability (right) among 6 in vitro translation reactions (3 reactions without Nsp1 and 3 reactions with Nsp1). See also: Figure S1.

### Nsp1-mediated translational inhibition is discriminatory, and immune response transcripts are selectively inhibited

We obtained RRS and RNA stability scores for a total of 32,979 sequences. We observed a slight overall reduction of log_2_RRS from a median of -0.06 to -0.26 when supplementing the in vitro translation reaction with Nsp1 (**Figure 2A**). This shift was due to reduced RRS for a sub-population rather than a global repression of initiation. Among the 32,979 UTRs tested, 3,085 (∼10%) showed significant reduction in ribosome recruitment with Nsp1 (**Figure 2B, Supplementary Table S2**). In parallel, we observed a significant reduction of RNA stability upon incubation with cell-free lysate and Nsp1 for 780 (0.02%) of 5′ UTRs tested (**Figure 2D, Supplementary Table S2**). While the majority of UTRs with reduced stability also had significantly lower RRS, a large portion (2,476) of translationally inhibited 5′ UTRs were not degraded by Nsp1 (**Figure S2A**). These results support that Nsp1’s ability to reduce ribosome recruitment to 5′ UTRs is largely independent of its mRNA degradation activity. We also compared intrinsic ribosome recruitment ability between UTRs with reduced stability with Nsp1 and all UTRs and noticed that UTRs destabilized by Nsp1 have higher intrinsic RRS (**Figure 2E**). This is consistent with previous reports that RNA cleavage activity of Nsp1 requires ribosome interaction, specifically the 40S subunit^13,15,42^, as UTRs that efficiently recruit ribosomes have more opportunities for Nsp1-mediated cleavage.

**Figure 2.**
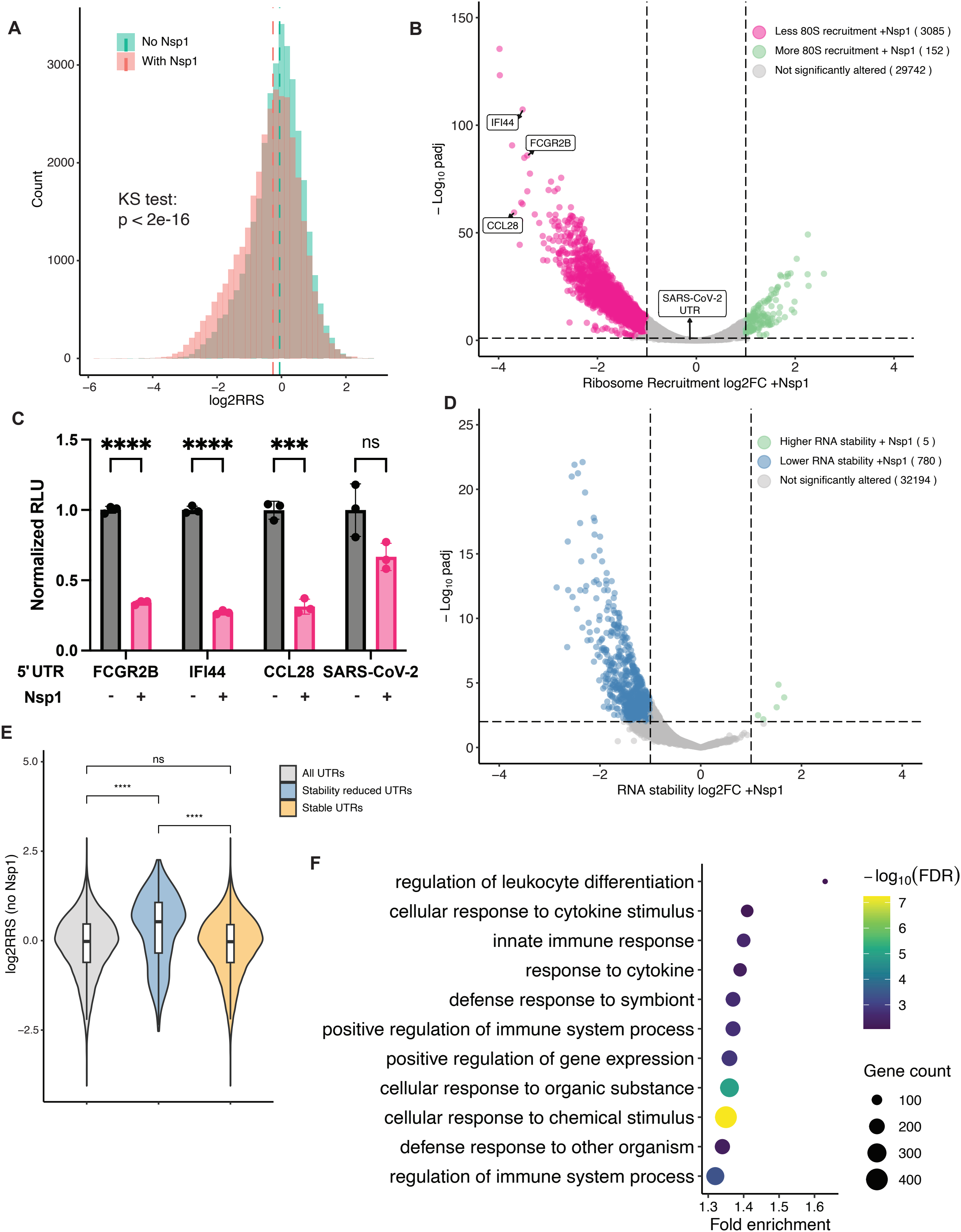
5′ proximal RNA secondary structure does not predict Nsp1 sensitivity of host mRNAs. (A). Secondary structure of full-length 5′ UTR of SARS-CoV-2 gRNA. Sequence and structure adapted from Miao et al. (2021). (B). DMS MaPseq-informed pairing probability comparison between Nsp1-sensitive UTRs (DEseq2 log2FC < -1 and padj < 0.01) and the most Nsp1-resistant UTRs (DEseq2 log2FC top 10%) in the 5′ proximal region. Top horizontal bar shows Benjamini-Hochberg adjusted Wilcoxon p-values. (C). Schematic representation of a pair of 5′ extension isoforms of the same gene, and calculation of ΔΔRRS as a measurement of differential Nsp1 sensitivity. (D). Analysis of 5′ extension sequences’ effect on Nsp1 sensitivity. P-values were obtained from a two-sided t-test on the isoform × Nsp1 interaction coefficient and adjusted using the Benjamini-Hochberg procedure. (E-F). Examples of DMS MaP-seq predicted secondary structures of two pairs of 5′ extension isoforms in which extensions result in reduced Nsp1 sensitivity. See also: Figure S3

Our results demonstrate that translational repression by Nsp1 is highly transcript specific. To assess potential functional importance of this selectivity, we performed gene ontology (GO) analysis on transcripts with significantly reduced RRS, reduced RNA stability, and significantly enhanced RRS, respectively. We observed that translationally inhibited UTRs are enriched for immune defense related terms, including response to cytokine (GO:0034097), defense response to other organism (GO: 0098542), positive regulation of immune system process (GO: 0002684), and regulation of immune system process (GO:0002682) (**Figure 2F**, Supplementary Table S3). No GO terms were significantly enriched among translationally enhanced UTRs or stability reduced UTRs.

Transcripts of some genes implicated in host response upon SARS-CoV-2 infection were drastically downregulated by Nsp1 at the level of translation initiation. The 20 UTRs with the largest fold-difference in ribosome recruitment include IFI44, an IFN-I-induced signaling regulator that is also a biomarker of COVID-19^43^; FCGR2B, an immune initiation related gene downregulated in SARS-CoV-2 infected lung tissues^44^; and CCL28, a mucosal-associated epithelial chemokine that is induced in SARS-CoV-2 infected patients^45^ (**Figure 2B**). The overall translation outcome of these immune-related UTRs in the presence of Nsp1 was validated with in vitro Luciferase reporter assays (**Figure 2C**). Taken together, our results indicate that Nsp1 preferentially represses the translation of a relatively small fraction of human mRNAs that includes host anti-viral genes. This unexpected biochemical selectivity is consistent with the previously reported biological role of Nsp1 in counteracting innate immune response^4,22^.

### 5′ UTR folding at cap-proximal regions does not predict Nsp1 sensitivity

Multiple studies have suggested that specific RNA sequences or structures render certain mRNAs, including those of SARS-CoV-2, resistant to repression by Nsp1^11,12,39,46,47^. Although our results indicate widespread resistance to Nsp1 at the level of translation initiation, we nevertheless interrogated our data for trends consistent with previous reports.

The transcriptome of SARS-CoV-2 includes 10 subgenomic mRNAs (sgRNAs), which share a common leader sequence with the full length 5′ UTR (**Figure S2B**). In our DART experiment, 5′ UTRs of SARS-CoV-2 sgRNAs generally displayed low RRS values (< Mean - SD, **Figure S2C**), indicating low translation initiation efficiency for these viral transcripts. This agrees with the observation that the virus dominates translation in infected cells by abundant viral transcripts instead of optimal initiation on individual viral transcripts ^22,48^. The 5′ proximal stem-loop 1 (SL1) region^3,38,49^, which is present in the UTRs of SARS-CoV-2 genomic RNA (**Figure 3A**) and sgRNAs, was found to be necessary and sufficient to grant resistance against Nsp1-mediated repression in reporter gene assays^9,50^. Specifically, mutating SL1 to disrupt predicted base pairs resulted in reduced protein production in the presence of Nsp1 ^11,46^. We therefore investigated whether RNA secondary structure, especially base pairing at the 5′ proximal region of 5′ UTRs, affects the response of human transcripts to Nsp1 mediated translational control.

**Figure 3.**
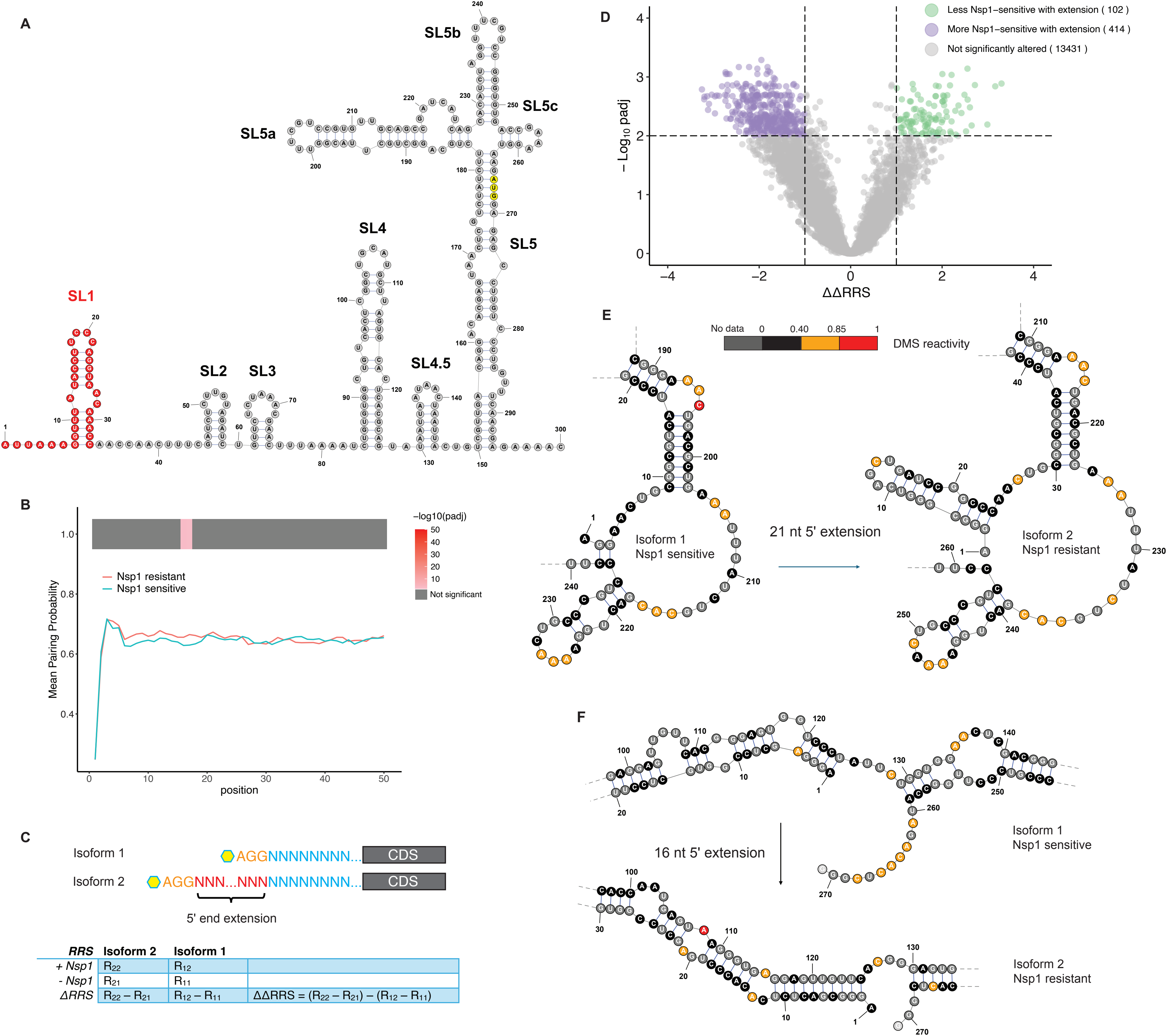
Nsp1 selectively inhibits translation initiation of 5′ UTRs of human transcripts with immunoregulatory functions. (A). Distribution of ribosome recruitment scores of tested 5′ UTRs in the presence and absence of Nsp1. Dashed lines show medians. Two-sample Kolmogorov–Smirnov (KS) test was performed to compare the two distributions. (B). DEseq2 analysis of differential ribosome recruitment of 5′ UTRs upon addition of Nsp1. To control for global changes in RNA abundance in the 80S fraction, a standard oligonucleotide spike-in pool was added immediately before RNA extraction for library preparation. (C). Validation of Nsp1 sensitivity for UTRs from selected immunoregulatory genes and SARS-CoV-2 genomic RNA by in vitro translation reactions with Fluc reporter mRNAs. Multiple unpaired t-tests were performed between -/+ Nsp1 groups (***: p ≤ 0.001, ****: p ≤ 0.0001, ns: p > 0.05). (D). DEseq2 analysis of differential RNA stability upon addition of Nsp1. As in (B), a spike-in pool was added to control for global changes. (E). Comparison between basal ribosome recruitment ability of all tested UTRs, UTRs destabilized by Nsp1 (log2FC < -1 and padj < 0.01), and stable UTRs (log2FC ≥ -1 or padj ≥ 0.01). Wilcoxon tests were performed between groups (****: p ≤ 0.0001, ns: p > 0.05). (F). Gene ontology (GO) enrichment analysis for UTRs significantly restricted by Nsp1. Enriched GO terms with - log10(FDR) > 2 and fold enrichment > 1.3 are plotted. Full list of enriched GO terms in Table S1. See also: Figure S2 and Table S3.

We explored the potential effect of 5′ UTR secondary structures on sensitivity to Nsp1 by performing dimethyl sulfate mutational profiling with sequencing (DMS MaP-seq) on the RNA oligonucleotide pool used for DART. Briefly, the RNA pool was folded in vitro or treated with denaturant prior to incubation with DMS to allow modifications at A and C residues. RNAs were reverse transcribed into full-length cDNAs with mutation signatures expected at modified positions^51^. Mutation rates obtained from sequencing (Supplementary Figure S4) were used to constrain in silico RNA secondary structure prediction and calculation of minimum free energy (MFE) of folded structures, pairing probability of individual nucleotides, and Shannon entropy of regions of interest. We observed a pronounced redistribution of DMS-dependent mutation rates at A and C upon RNA folding as expected (**Figure S3A**). The MFE and GC contents of 5′ UTRs showed weak positive correlations with changes in ribosome recruitment upon addition of Nsp1 protein (**Figures S3B** and **S3C**), suggesting that more base-pairing overall is slightly associated with Nsp1 sensitivity, not resistance. To evaluate structural effects at the 5′ proximal region, we compared DMS reactivity-informed pairing probability between a subset of Nsp1-resistant and Nsp1-sensitive UTRs, and observed no significant difference in base pair formation between the two groups (**Figure 3B**). Similarly, structure flexibility and predictability as indicated by Shannon entropy is similar between sensitive and resistant UTRs (**Figure S3E**). A significant difference in pairing probability and Shannon entropy near the AUG start codon (**Figure S3D** and **S3F**) is likely due to different lengths of GFP coding sequence included in these groups of RNAs, as explained below.

The UTR pool we used for DART contains alternative isoforms of the same gene that are naturally generated through alternative splicing and different transcription start sites. For more sensitive assessment of potential 5′ proximal effects, we focused on pairs of 5′ UTR isoforms that differ only at the 5′ end due to an extended sequence in one isoform, with difference in Nsp1 sensitivity indicated with ΔΔRRS value (**Figure 3C**). To investigate if 5′ extension sequences significantly altered Nsp1 sensitivity in the 13,947 isoform pairs examined, we fit a linear model to RRS measurements, including isoform identity, presence of Nsp1, and their interaction as explanatory variables, and performed a two-sided t-test on the isoform × Nsp1 interaction coefficient (**Figure 3D, Supplementary Table S5**). We found 102 5′ extended sequences that made a 5′ UTR significantly more resistant to Nsp1 and 414 extended sequences that made the UTRs more sensitive (**Figure 3D**). Among the isoform pairs with significant differences in Nsp1 sensitivity, we noticed diverse structural effects from the 5′ extended sequences that confer increased Nsp1 resistance. Some 5′ extensions form a local stem-loop structure similar to the SL1 region of SARS-CoV-2 UTR (**Figure 3E**), while others result in altered folding across the entire RNA oligonucleotide (**Figure 3F**). Taken together, these results do not support a broadly deterministic effect of cap-proximal RNA structure on the Nsp1 sensitivity of 5′ UTRs.

### Nucleotide composition in 5′ proximal region associates with Nsp1 sensitivity

It has been proposed that 5′ proximal A/U content facilitates the escape of SARS-CoV-2 UTR and a small group of human UTRs from Nsp1 translation repression, and presence of G’s in a specific 5′ proximal window of 5′ UTRs abolishes the capability of escape^12^. To systematically characterize 5′ UTR sequence characteristics associated with Nsp1 translation inhibition, we compared nucleotide composition within the cap-proximal 15-nt window between Nsp1-sensitive and insensitive UTRs (**Figure 4A-D**). Nsp1-sensitive UTRs are rich in adenosine (**Figure 4A**) and scarce in cytidine (**Figure 4C**), while guanosine composition associates with Nsp1 sensitivity in a location-dependent manner (**Figure 4D**). To evaluate dose-dependent effects of each nucleotide in the cap-proximal region, we compared Nsp1 sensitivity between 13,947 5′ UTR isoform pairs that differ only at the 5′ end due to an extended sequence in one isoform, and summarized changes in Nsp1 sensitivity (as demonstrated by ΔΔRRS values) based on net changes in number of each nucleotide in position windows 1-6 (**Figure 4E**) and 7-12 (**Figure 4F**). Consistent with global nucleotide frequency comparisons in **Figure 4A-D**, we observed that increasing adenosines in positions 1-6 increased Nsp1 sensitivity (as evidenced by more negative ΔΔRRS, **Figure 4E**, first panel), while increased cytidine composition in positions 7-12 reduced Nsp1 sensitivity (more positive ΔΔRRS, **Figure 4F**, third panel). Guanosine reduced Nsp1 sensitivity in the first 6 nucleotides (Figure 4E, fourth panel), while the effect in positions 7-12 is the opposite (**Figure 4F**, fourth panel). Overall, our sensitive pair-wise comparison of alternative 5′ UTR isoforms revealed that 5′ proximal nucleotide composition has position-specific effects on sensitivity to translational repression by Nsp1.

**Figure 4.**
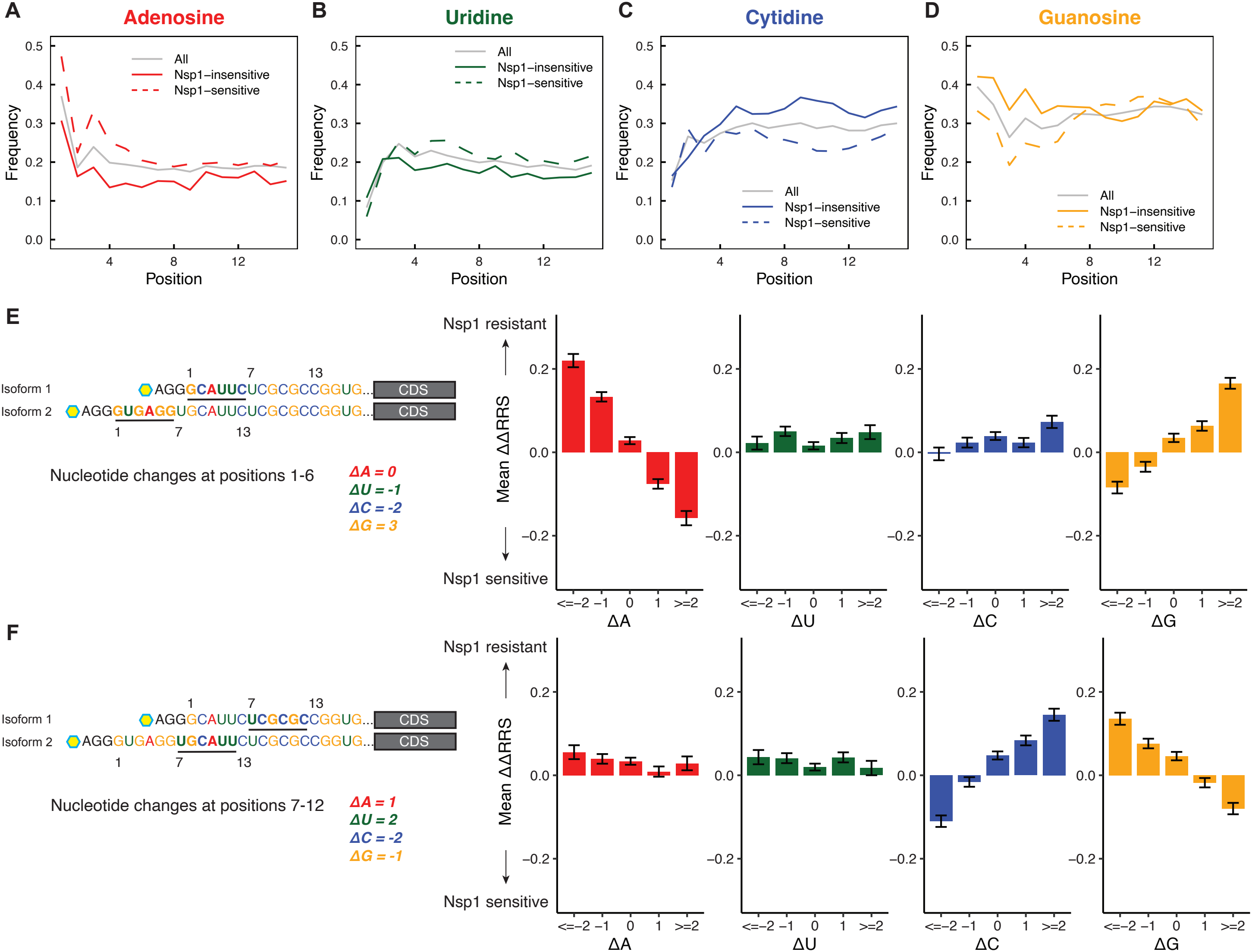
5′ proximal nucleotide composition associates with Nsp1 sensitivity. (A-D). Nucleotide frequencies in the first 15 nucleotide window of Nsp1-sensitive (DEseq2 log2FC < -1 and padj < 0.01), Nsp1-insensitive (DEseq2 log2FC top 10%), and all UTRs. (E-F) Gain and lose of nucleotides in the first 6 positions (E) and positions 7-12 (F) between 5′ extension isoform pairs affect Nsp1 sensitivity. See also: Figure S4.

### Nsp1 preferentially inhibits translation initiation of 5′ UTRs longer than 50 nucleotides

We noticed that 5′ extensions, which increased overall 5′ UTR length, were more likely to increase Nsp1 sensitivity: 414 UTRs are more sensitive with extension compared to 102 less sensitive (**Figure 3D**). We therefore explored the possibility that 5′ UTR length affects Nsp1 sensitivity. Comparing Nsp1-induced fold change in RRS values within groups of UTRs of the same length revealed a striking trend (**Figure 5A**): UTRs that are shorter than 50 nt are almost all insensitive to Nsp1 inhibition. UTRs with length between 50 – 80 nt showed progressive increment in sensitivity with increased length. UTRs longer than 80 nt are susceptible to Nsp1 translation inhibition, with sequence-dependent variations within the same length group. Similarly, the proportion of UTRs significantly repressed for ribosome recruitment (as indicated by RRS log2FoldChange < -1 and p_adj_ < 0.01) increases with length for UTRs within the 49 – 80 nt length window and varies for longer UTRs (**Figure 5B**). We observed a similar trend with oligonucleotides carrying endogenous coding sequences downstream of 5′ UTRs, ruling out the possibility that the effect of UTR length is the consequence of artifacts caused by GFP coding sequences (**Figure S5A**). To determine whether 5′ UTR length per se is sufficient to determine Nsp1 sensitivity, we designed reporter mRNA constructs with artificial single-stranded UTRs (ssUTRs) ranging from 20 – 80 nt and performed translation assays in the presence of Nsp1(**Figure S5B**). We detected no difference in Nsp1 sensitivity. Rather, these artificial UTRs are all insensitive to Nsp1 in comparison to MACF1, a gene with an Nsp1-sensitive UTR in our DART assay. Together, these data suggest that not 5′ UTR length per se—but some other property of 5′ UTRs that correlates with length—plays a role in determining specificity of Nsp1 translational repression.

**Figure 5.**
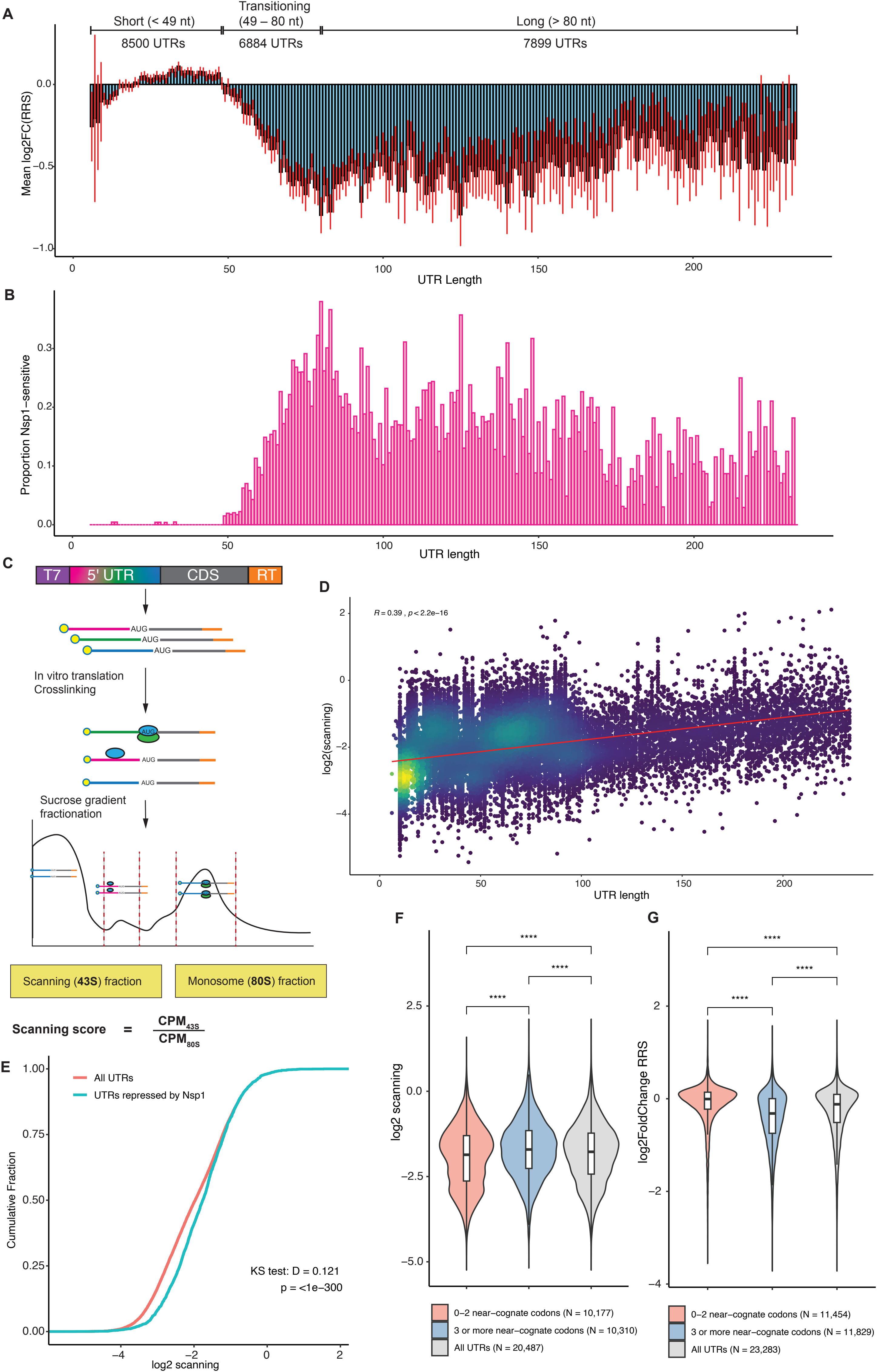
Long, slow-to-scan UTRs display higher sensitivity to Nsp1 translation inhibition. (A) Changes in Nsp1 sensitivity with 5′ UTR length. Each blue bar represents mean log2FoldChange RRS of a group of UTRs with the same length. Red error bars represent 95% confidence interval. (B). Proportion of Nsp1-sensitive UTRs (DEseq2 hits in Figure 2B) across UTR length groups. (C). Schematic workflow and data processing of a scanning assay. (D). Correlation between scanning scores vs. UTR length. (E). Cumulative fraction of scanning scores between all UTRs and Nsp1 sensitive UTRs (DEseq2 log2FC < -1 and padj < 0.01). (F-G). Scanning score (F) and Nsp1 sensitivity (G) comparison between UTRs with 0-2 near-cognate start codons, UTRs with >3 near-cognate start codons, and all UTRs. See also: Figure S5

### Slow-to-scan 5′ UTRs display higher sensitivity to Nsp1-mediated translation inhibition

For a typical eukaryotic mRNA, translation initiation involves recruitment of a 43S pre-initiation complex to the cap-proximal region of the mRNA. The pre-initiation complex scans through the 5′ UTR in search for an AUG start codon. The observed length cutoff for Nsp1-insensitive UTRs (49-nt) coincides with a previously reported 50-nt ‘blind spot’ for start codon recognition near the 5′ end of mRNAs. This ‘blind spot’ was rationalized structurally as the minimum UTR length required for the 43S PIC to undergo 5′ to 3′ scanning to reach the initial AUG^52^. Therefore, we hypothesized that Nsp1 inhibition of translation is scanning dependent. According to our model, long UTRs are more likely to be inhibited by Nsp1 due to generally longer times spent scanning, and Nsp1-sensitive 5′ UTRs of any length are intrinsically slower in scanning. To test this hypothesis, we performed a high-throughput scanning assay to compare scanning efficiency among human 5′ UTRs (**Figure 5C**). Slower scanning UTRs are expected to show higher 43S occupancy compared to 80S. The RNA oligonucleotide pool used for DART was incubated with HeLa cytoplasmic extract and cycloheximide prior to crosslinking to stabilize 43S PICs during sucrose gradient fractionation. RNAs collected from 43S and 80S fractions were used for library preparation and sequencing. For each UTR in the pool, a scanning score was calculated based on the abundance of the UTR in 43S fraction relative to 80S fraction (**Figure 5C, Supplementary Table S6**). We observed a positive correlation between UTR length and scanning scores (**Figure 5D**), consistent with our expectation that scanning takes more time for longer UTRs.

Next, we compared scanning scores between all UTRs and the subset of Nsp1-repressed UTRs (**Figure 5E**). The distribution of scanning scores skews significantly towards the positive side for Nsp1-repressed UTRs, consistent with a relationship between Nsp1 sensitivity and slow 43S PIC scanning. As a further test of the relationship between scanning time and Nsp1 sensitivity, we examined the behavior of UTRs with near-cognate start codons such as CUG and GUG that may result in a temporary pause of 43S PIC and increased scanning time^53–55^. Among UTRs in our RNA oligonucleotide pool, those that carry 3 or more CUG/GUG codons exhibited slowed scanning (**Figure 5F**) and increased Nsp1 sensitivity (**Figure 5G**) compared to UTRs with fewer than 3 near-cognate codons. Taken together, these data suggest that Nsp1 preferentially inhibits host 5′ UTRs that are intrinsically slower at scanning or otherwise take a longer time to transition from a loaded 43S PIC to a fully assembled 80S ribosome.

## DISCUSSION

The Nsp1 protein from SARS-CoV-2 mediates host shutoff by multiple mechanisms including repression of translation initiation. The binding location of Nsp1’s C-terminus in the mRNA channel of the 40S ribosome as revealed by structural studies^4–6^ led to the consensus view that Nsp1 globally suppresses initiation and raised interest in identifying RNA features that permit viral mRNA translation. We have previously established DART as a high-throughput approach to measure translation initiation ability of defined 5′ UTRs in biochemically tractable cell-free systems^29,30^. Here, we applied DART to evaluate perturbation of translation initiation by SARS-CoV-2 Nsp1. This experimental design and a relatively short incubation time of 30 minutes enabled us to isolate the direct effects of Nsp1 on translation initiation from other effects of Nsp1 expression and viral infection including inhibition of mRNA export and decreased mRNA stability ^14,20,42^. One main conclusion of this study is that SARS-CoV-2 Nsp1 very selectively represses translation initiation of a subset of host transcripts, approximately 10% of more than 30,000 human 5′ UTRs surveyed. We demonstrated an enrichment of immune regulatory functions in Nsp1-repressed human 5′ UTRs, which is congruent with previous understanding that Nsp1 is an important viral factor that counteracts host immune response^4,10,22^.

The selectivity of translational repression by Nsp1 was unexpected given structural evidence that Nsp1 occupies the mRNA channel on the 40S ribosome, creating a steric clash with the path the mRNA must take to initiate translation^4–6,10^. However, our results can be understood in light of prior evidence that Nsp1’s association with the mRNA channel is dynamic and in competition with accommodation of the mRNA^8^.

We delved into several potential mechanistic explanations for differential Nsp1 sensitivity of human 5′ UTRs. Multiple studies have shown that viral mRNAs’ ability to escape Nsp1-mediated repression depends on the SL1 region of the viral 5′ UTR^9–11,56,57^, leading to a hypothesis that 5′ proximal RNA folding is important. However, we did not observe consistent differences in RNA folding pattern between Nsp1-sensitive and Nsp1-insensitive host 5′ UTRs. Given the evidence that nucleotide sequence in SL1 and amino acid sequences in Nsp1 likely co-evolved and jointly determine the outcome of viral translation in a species-specific manner^46^, we speculate that viral SL1-confered resistance to Nsp1 is a finetuned, viral-specific mechanism, which is absent in the host transcriptome due to the lack of the specific evolutionary pressure.

In contrast to the lack of correlation between cap-proximal RNA structure and Nsp1 resistance, we demonstrated a notable trend of how Nsp1 sensitivity changes with 5′ UTR length. Given variable Nsp1 sensitivity among long UTRs (**Figure 5A**) and the observation that artificial structureless UTRs of different length showed no difference in Nsp1 sensitivity (**Figure S5B**), we posit the effect of UTR length on Nsp1 sensitivity is indirect. We propose a model that Nsp1 preferentially inhibits translation initiation of long and slow-to-scan 5′ UTRs, while it is more permissive for short and fast-to-scan 5′ UTRs (Graphical abstract). Our model is consistent with Nsp1-resistant initiation on some longer 5′ UTRs. Indeed, extending the length of 5′ UTR by unstructured sequences only moderately affects initiation efficiency and sensitivity to scanning perturbation, while extensive secondary structures have a stronger effect^58^. A longer UTR leads to a higher chance of 43S PICs encountering secondary structures and other sequence elements that impose obstacles in scanning. It has been shown by Lapointe et al. that Nsp1 effectively interacts with 40S ribosomal subunits with open conformation and inefficiently associates with 80S monosome assembled on an mRNA^8^. From our data and the observations by Lapointe et al, we further infer that Nsp1 may compete with mRNAs undergoing accommodation and scanning which results in RNA dissociation and inhibition of initiation. Fast-scanning UTRs and short UTRs that initiate without scanning undergo a faster process in assembling an 80S monosome and therefore experience a shorter Nsp1-vulnerable stage. It has also been proposed that Nsp1 blocks threading but allows slotting of mRNA into the 43S PIC^59^. Since the 50-nt blind-spot in start codon recognition has been taken as an evidence for mRNA slotting^52^, our observation of length-dependent Nsp1 sensitivity is compatible with the potential distinction between Nsp1’s effect on threading and slotting based translation initiation mechanisms.

Our results provide some support for a role of 5′ proximal nucleotide composition in affecting sensitivity to translational repression by Nsp1. Previous ribosome profiling revealed a frequent presence of 5′ terminal oligopyrimidine (TOP) motifs among transcripts that are highly translated in Nsp1-expressing cells^39^. While we observed no significant correlation between 5′ proximal uridine content and Nsp1 sensitivity, our data suggest that cytidine residues in nucleotide positions 7-12 confer Nsp1 resistance. This is partially consistent with the conclusion from Chen et al.’s mutagenesis-based study that introduction of C’s in 5′ UTRs enhanced protein production in the presence of Nsp1^12^. Our data indicate diversified and more position-dependent effects of guanosines on Nsp1 sensitivity. Previous mutagenesis-based and high-throughput studies generally agree that G residues associate with reduced translation in the presence of Nsp1^12,39,59^, and location-specific effects of G have been inferred from altering the 5′ UTR sequence of an Nsp1-resistant host transcript^47^. Our finding that G’s in positions 7-12 increase Nsp1 sensitivity overlaps with Galbraith et al.’s reported sensitivity window of nucleotides 10-18^47^. In addition, we also observed an opposite effect of G’s in positions immediately adjacent to 5′ cap and a similar effect by adenosines in the same window. Since GA-rich sequence near the cap is the preferred binding sequence for eIF4A^60,61^, we speculate that Nsp1 may interfere with an eIF4A-mediated activity such as RNA unwinding, accommodation, or scanning.

With the perspective that 5′ UTR length is an important factor in predicting Nsp1 sensitivity, we re-visited the correlation between 5′ proximal nucleotide composition and Nsp1 sensitivity. We repeated the comparison of nucleotide changes between 5′ UTR isoform pairs and Nsp1 sensitivity described in **Figure 4E-F** focusing on 5′ UTRs longer than 80 nt (**Figure S4**). This analysis recapitulated the position-specific, dose-dependent effects of A’s, C’s and G’s on Nsp1 sensitivity, suggesting that these effects are independent of UTR length. It remains unclear whether the importance of 5′ nucleotide composition is related to scanning efficiency of the 43S PIC. It is possible that nucleotide context in the cap-proximal region directly affects 43S PIC recruitment and mRNA accommodation. In our high-throughput scanning assay, we are unable to distinguish between UTRs in the scanning process and UTRs with a 43S PIC recruited but not yet accommodated. Further studies are needed to distinguish differences between 5′ UTRs in the processes of PIC recruitment and RNA accommodation and determine whether Nsp1 affects these processes differently for specific mRNAs.

### Limitations of the study

SARS-CoV-2 infection may cause other changes in the translation machinery beyond expression of Nsp1. SARS-CoV-2 infection induces eIF2α phosphorylation and integrated stress response^62,63^, and also leads to increased mTORC1 activity^64^. These could affect UTR-specific responses to Nsp1.

Our high-throughput assay identified Nsp1-sensitive 5′ UTRs as having higher 43S to 80S ratios. Although our results are consistent with certain 5′ UTRs taking a longer time to assemble a fully initiated 80S ribosome from an initially recruited 43S PIC, the assay does not directly measure 43S scanning time. Single-molecule methods could enable a direct test of the hypothesis that Nsp1-sensitive 5′ UTRs are slower to scan.

We observed relatively mild effects of Nsp1 on RNA stability in our in vitro system. Given that codon usage has been reported to alter the outcome of Nsp1-mediated RNA degradation^59^, it is possible that translation elongation and presence of coding sequence is required for efficient RNA cleavage and subsequent degradation. As DART assay allows direct interrogation of translation initiation at 5′ UTRs without the confounding effect of translation elongation, the potential effect of coding sequence on Nsp1 activity is concealed. Meanwhile, the 5′ UTR-containing oligonucleotide may have been cleaved by Nsp1 at positions close to the 5′ end as previously reported^15^ and have already successfully recruited a ribosome before being degraded, which may have undermined the RNA destabilization effect of Nsp1 observed in DART assay.

## RESOURCE AVAILABILITY

Requests for resources, reagents or information should be directed to and will be fulfilled by the lead contact, Wendy V. Gilbert

Raw and analyzed data from high-throughput sequencing experiments have been deposited on the GEO (https://www.ncbi.nlm.nih.gov/geo/) under accession number GSE355663.

## METHOD DETAILS

### STAR★Methods

#### KEY RESOURCE TABLE

| REAGENT or RESOURCE | SOURCE | IDENTIFIER |
|---|---|---|
| **Cell lines and biological samples** |  |  |
| HeLa cytoplasmic extract | Ipracell | Cat#CC-01-40-50 |
| A549 | ATCC | #CCL-185 |
| Huh7.5 | ATCC | #CVCL-7927 |
| **Antibodies and recombinant proteins** |  |  |
| Rabbit anti Nsp1 | ThermoFisher | MA5-47043 |
| Mouse anti RPS6 | Santa Cruz | SC74459 |
| Rabbit anti GAPDH | Sigma-Aldrich | G9545 |
| **Chemicals and commercial kits** |  |  |
| Phusion high-fidelity DNA polymerase | NEB | Cat#M0530L |
| Megashortscript T7 Transcription kit | ThermoFisher | Cat#AM1354 |
| Megascript T7 Transcription kit | ThermoFisher | Cat#AMB13345 |
| DNA Clean & Concentrator-5 | ZYMO Research | D4014 |
| CleanCap AG reagent | Trilink | N7113 |
| CleanCap AU reagent | Trilink | N7114 |
| TURBO DNase | Invitrogen | AM2238 |
| Cycloheximide | Millipore Sigma | Cat#01810 |
| Phenylmethanesulfonyl fluoride (PMSF), 0.1 M solution | Millipore Sigma | Cat#93482 |
| cOmplete EDTA-free protease inhibitor cocktail | Millipore Sigma | Cat#11836153001 |
| Creatine phosphokinase | Millipore Sigma | Cat#C3755 |
| T4 RNA ligase 1, high concentration | NEB | M0437M |
| SuperScript III reverse transcriptase | ThermoFisher | Cat#18080-044 |
| Induro reverse transcriptase | NEB | M0681L |
| Phenol solution | Sigma-Aldrich | P4682 |
| Phenol:chloroform:IAA 25:24:1, pH 6.6 | ThermoFisher | AM9732 |
| Dynabeads MyOne Silane | Invitrogen | 37002D |
| AMPure XP beads for DNA cleanup | Beckman Coulter | A63881 |
| Formaldehyde | ThermoFisher | Prod#28906 |
| Dithiobis(succinimidyl propionate) (DSP) | ThermoFisher | A35393 |
| Bright-Glo Luciferase assay system | Promega | E2610 |
| Dimethyl sulfate (DMS) | Millipore Sigma | D186309 |
| **Oligonucleotides** |  |  |
| 5' UTR oligonucleotide pool | Lewis et al. |  |
| See Supplementary Table S7 for oligonucleotide sequences |  |  |
| **Software and algorithms** |  |  |
| DART data processing pipeline | Lewis et al. | https://doi.org/10.5281/zenodo.14181557 |
| **Deposited data** |  | GEO: GSE355663 |

##### Experimental Model and Study Participant Details

###### Cell lines and viral infection

Human lung carcinoma cells (A549) (ATCC, #CCL-185) stably transduced with human ACE2 and TMPRSS2 (A549-AT) and human hepatoma cells (Huh7.5) (ATCC, #CVCL-7927), which express low endogenous levels of ACE2 were used as a comparison^65^. For infection experiments, A549-AT and Huh7.5 cells were infected with replication-competent infectious clone of SARS-CoV-2 expressing the fluorescent reporter mNeonGreen (SARS-CoV-2-mNG)^66^ at a multiplicity of infection (MOI) of 0.2 or 2. Cells were harvested at 8 hours or 24 hours post-infection (hpi) for subsequent analysis.

###### Western blots

Infected cells were lysed with RIPA buffer for western blot analysis. To directly compare Nsp1 concentration in infected lysate and the DART condition, samples with HeLa extract supplemented with varied concentration of purified recombinant Nsp1 were included in parallel. 10 μg total protein per sample was resolved by 12% SDS-PAGE and subjected to immunoblotting with the following antibodies: rabbit anti Nsp1 (1:1000 dilution, ThermoFisher Scientific MA5-47043), mouse anti RPS6 (1:5000 dilution, Santa Cruz SC74459), rabbit anti GAPDH (1:2000 dilution, Sigma-Aldrich G9545).

###### 5′ UTR pool design and synthesis

DNA oligonucleotide pool carrying human 5′ UTRs are designed as described in Lewis et al.^30^ and purchased from Twist Bioscience. Briefly, this pool contains >30,000 5′ UTR-containing sequences from transcripts expressed in human tissues with length ranging from 5–233 nucleotides. Among all the oligos, 29,978 were 5′ UTRs concatenated with EGFP CDS and 5,922 contains endogenous CDS sequences. T7 promoter with initiator sequences for co-transcriptional capping (GCTAATACGACTCACTATAAGG) was added to the 5′ end of all oligos and a primer binding sequence (CACTCGGGCACCAAGGAC) was added to the 3′ end. All upstream ATGs within the 5′ UTRs were changed to AGT and coding sequences were trimmed from the 3′ end so that total length of oligos are 300 nucleotides. DNA oligonucleotides carrying the full-length SARS-CoV-2 5′ UTR was designed to carry either partial viral coding sequence or GFP coding sequence, T7 promoter with initiator sequences (GCTAATACGACTCACTATA) at the 5′ end and the same primer binding sequence (CACTCGGGCACCAAGGAC) at the 3′ end.

For RNA production, the designed oligonucleotide pool was PCR amplified with forward primer OKA65 and barcoded reverse primers NovaBar_1–6. The PCR product was purified with DNA Clean & Concentrator-5 (ZYMO Research D4014). RNA oligonucleotide pool was in vitro transcribed by runoff T7 transcription using the MEGAshortscript T7 transcription kit (ThermoFisher AM1354) and CleanCap AG reagent (Trilink N-7113, for human 5′ UTR pool) or AU (Trilink N-7114, for SARS-CoV-2 5′ UTR oligonucleotides). DNA template was degraded by TURBO DNase (Invitrogen AM2238). RNAs were purified on 8% denaturing polyacrylamide gels and recovered through isopropanol precipitation.

###### In vitro translation, 80S isolation, and RNA extraction for DART

SARS-CoV-2 Nsp1 protein was expressed in Escherichia coli BL21(DE3) cells and purified as previously described^16^. For each DART reaction, 20 picomoles of human UTR pool RNA and 0.02 picomoles of SARS-CoV-2 UTR RNA were added to 250 μL in vitro translation reaction containing 125 μL of Hela cytoplasmic extract (Ipracell CC-01-40-50), 16 mM HEPES KOH pH 7.4, 40 mM potassium glutamate, 2 mM magnesium glutamate, 0.8 mM ATP, 0.1 mM GTP, 20 mM creatine phosphate, 0.1 mM spermidine, 165 μg creatine phosphokinase, 1.6 mM DTT, 2mM PMSF, 140 units of RNasin Plus, 1X cOmplete EDTA-free protease inhibitor cocktail, and 0.5 mg/mL cycloheximide. Each reaction contains either 32 nM Nsp1 protein or equal volume of Nsp1 storage buffer. Reactions were incubated at 37 °C for 30 minutes while shaking at 600 RPM. Following translation reaction, 25 μL (10% volume) of reactions were flash-frozen and reserved as translation reaction samples and the remaining 90% were immediately subjected to sucrose gradient fractionation for 80S isolation. 80S isolation was performed with 10-50% sucrose gradient as previously described^30^. Gradients were fractionated with continual monitoring of absorbance at 260 nm (A_260_), and fractions corresponding to the 80S peak was collected. Prior to RNA extraction, 0.02 pmol of 300 nt standard control oligonucleotide pool was added to each 80S and translation reaction sample. RNAs were then purified via consecutive extraction with hot acid phenol, phenol:chloroform:IAA, and chloroform followed by precipitation with isopropanol as previously described^30^.

###### In vitro translation, crosslinking, fractionation, and RNA extraction for scanning assays

Translation reactions were performed similar to DART experiment described above. Briefly, 28 picomoles of human UTR pool was added to 350 μL in vitro translation reaction containing 175 μL of Hela cytoplasmic extract, 16 mM HEPES KOH pH 7.4, 40 mM potassium glutamate, 2 mM magnesium glutamate, 0.8 mM ATP, 0.1 mM GTP, 20 mM creatine phosphate, 0.1 mM spermidine, 165 μg creatine phosphokinase, 1.6 mM DTT, 2mM PMSF, 140 units of RNasin Plus, 1X cOmplete EDTA-free protease inhibitor cocktail, and 0.5 mg/mL cycloheximide. Reactions were incubated at 37 °C for 30 minutes while shaking at 600 RPM then incubated on ice for exact 1 minute to be cooled down to room temperature. For crosslinking, 300 μL translation reaction were mixed with 75 μL 5x crosslinking buffer [50 mM MgCl_2_, 2 mM cycloheximide, 0.13% formaldehyde, 2.5 mM dithiobis(succinimidyl propionate) (DSP), 5x PBS] and incubated at room temperature for 15 minutes, then quenched with 75 μL 2.5 M glycine and incubated on ice for 5 minutes.

Reactions were loaded onto 5%–45% sucrose gradient containing 10 mM Tris HCl pH 7.5, 10 mM MgCl_2_, 160 mM KCl, 2 mM DTT, 0.1 mg/mL cycloheximide, 100 μM GTP, and centrifuged at 35,000 RPM for 5 hours at 4°C in a Beckman SW41 rotor. Gradients were fractionated using a Biocomp Gradient Station (Biocomp Instruments) with A_260_ monitoring and fractions corresponding to 43S and 80S peaks were collected and pooled separately. 0.028 pmol of 300 nt standard control oligonucleotide pool was spiked into each 43S and 80S sample. To reverse crosslinking and extract RNA, 700 μL acid phenol:chloroform and 67 μL crosslinking reversal solution (10% SDS, 125 mM EDTA, 50 mM DTT) were added per 600 μL fraction volume. The mixture was incubated at 65°C for 45 minutes, shaking at 1000 RPM, and cooled on ice for 5 minutes. After centrifugation to separate the aqueous and the organic layers, the aqueous phase was transferred to a new tube containing equal volume of acid phenol:choloroform for a second extraction. A final extraction was performed with equal volume of chloroform, and the RNA was subsequently precipitated with isopropanol.

###### DART library preparation

RNAs from the 80S fractions, 43S fractions, translation reaction samples, and in vitro transcription input was reverse transcribed using Superscript III (Invitrogen 18080093) and primer DART_RT_Nova. RNA templates were degraded via addition of 2 μL 1M NaOH and incubation at 98°C for 30 minutes, followed by neutralization with 2 μL 1M HCl. The resulting cDNA was gel-purified and ligated to the adaptor DART_5′Adaptor with High Concentration T4 RNA ligase 1 (NEB M4037M). The ligated cDNAs were purified with Dynabeads MyOne Silane (Invitrogen 37002D). Libraries were amplified using i7 and i5 primer sets, purified with AMpure XP beads (Beckman Coulter A63881) and gel, then sequenced with Novaseq 6000.

###### In vitro luciferase assays

A T7 promoter with initiator sequences for co-transcriptional capping (GTAATACGACTCACTATAAGG) followed by 5′ UTR sequences of interest were cloned into a plasmid immediately upstream of GFP coding sequence followed by a 15-amino-acid glycine-serine linker, Firefly luciferase coding sequence, and a 60-nt poly(A) tail. The plasmids were linearized immediately after the poly(A) sequence and used as templates for run-off T7 in vitro transcription using the MEGAscript T7 transcription kit (Invitrogen AMB13345). RNAs were purified with Monarch Spin RNA Cleanup Kit (NEB #T2060) for in vitro translation assays.

In vitro luciferase assays were performed by incubating 5 nM luciferase reporter mRNAs in 10 μL reaction containing 16 mM HEPES KOH pH 7.4, 0.1 mM spermidine, 0.8 mM ATP, 0.1 mM GTP, 40 mM potassium glutamate, 2 mM magnesium glutamate, 20 mM creatine phosphate, 1 μg creatine phosphate kinase and various concentration of Nsp1 protein. Reactions were incubated at 37°C for 30 minutes and stopped by adding 10 μL ice-cold passive lysis buffer (Promega E1941). Firefly luciferase activity was measured using Bright-Glo reagent (Promega E2610) on a luminometer.

###### DMS-MaPseq and library preparation

RNA oligonucleotide pool carrying human 5′ UTR sequences were produced as described in “5′ UTR pool design and synthesis” section. For DMS probing, 2 μg RNA was denatured by heating at 95°C for 2 minutes and folded by incubating in 300 mM sodium cacodylate for 10 minutes, adding 6 mM MgCl_2_ and additional 20-minute incubation at 37°C. RNA was treated with 3% DMS at 37°C for 2 minutes, and quenched with 30% volume of β-mercaptoethanol. For denatured control, RNA was incubated with 50% formamide and 4 mM EDTA at 95°C for 2 minutes prior to DMS treatment. RNAs were purified via ethanol precipitation and reverse-transcribed using Induro reverse transcriptase (NEB M0681) and primer DART_RT_Nova. Libraries were prepared as described above and sequenced via Novaseq pair-end 2×150 method.

###### Data Processing

Raw fastq files from DART, scanning assay, and DMS MaPseq was processed as previously described for demultiplexing, adaptor trimming, PCR duplex collapsing and UMI removal^30^. The processed reads were mapped to the pool sequences using STAR^67^. For DART and scanning assays, the following parameters were used: soloStrand = Forward; alignSJoverhangMin = 999; alignIntronMax = 1; alignIntronMin = 999; outFilterMismatchNmax = 1. For DMS MaPseq, same parameters were used except that outFilterMismatchNmax was set as default.

For DART and scanning assay, 5′ UTR-containing sequences with read coverage greater than 10 in all samples were selected for subsequent analysis. As a control for global effect, count per million (CPM) values for oligos in 80S, 43S and translation reaction were normalized to the relative abundance of the standard control oligo pool in the same experiment. Ribosome recruitment score for each 5′ UTR sequence was calculated by dividing CPM in 80S fraction by CPM in in vitro transcription input. RNA stability score for each sequence was obtained by dividing CPM in translation reaction by CPM in in vitro transcription input. Comparison of transcript abundance in 80S and translation reactions were carried out using DEseq2^68^. Gene ontology enrichment analysis was performed with the PANTHER classification system^69,70^ by querying a list of unique gene IDs associated with significantly downregulated 5′ UTR sequences against a control list of gene IDs representing the entire 5′ UTR pool.

For DMS MaPseq, the coverage and mutation rate for each position were calculated and averaged within replicates using a house-developed script described previously^30^. The sequences with a coverage of < 400 reads were removed from further analysis. For each sequence, the mutation rates on A/C positions were normalized to a 0-1 scale, while U/G positions were not considered. The mutation rates were used to predict base pairing probability using RNAfold from the ViennaRNA package^71^. The Shannon entropy of base pairing was calculated as previously described^72^.

## Acknowledgements

We thank all members of the Gilbert lab for discussions and feedback of the manuscript. We thank Drs. Michael Vetick and Swapnil C. Devarkar from the Xiong lab for discussions on this study. We thank Dr. Isaac Vock for advice on statistical analyses. This work was supported by the National Science Foundation (MCB-2330451 to W.V.G) and the American Cancer Society (PF-23-1144579-01-RMC to D.J.). Illumina sequencing in this study was supported by the National Institute of General Medical Sciences of the National Institutes of Health under Award Number 1S10OD030363-01A1.

## Author contributions

D.J. and W.V.G. conceived the project. D.J., S.B., Z.Z., and K.A. performed experiments. D.J. and K.A. analyzed high-throughput sequencing data. W.V.G. supervised the study. D.J. wrote the first draft of the manuscript. All authors discussed the results and edited the manuscript.

---

**Figure S1.**
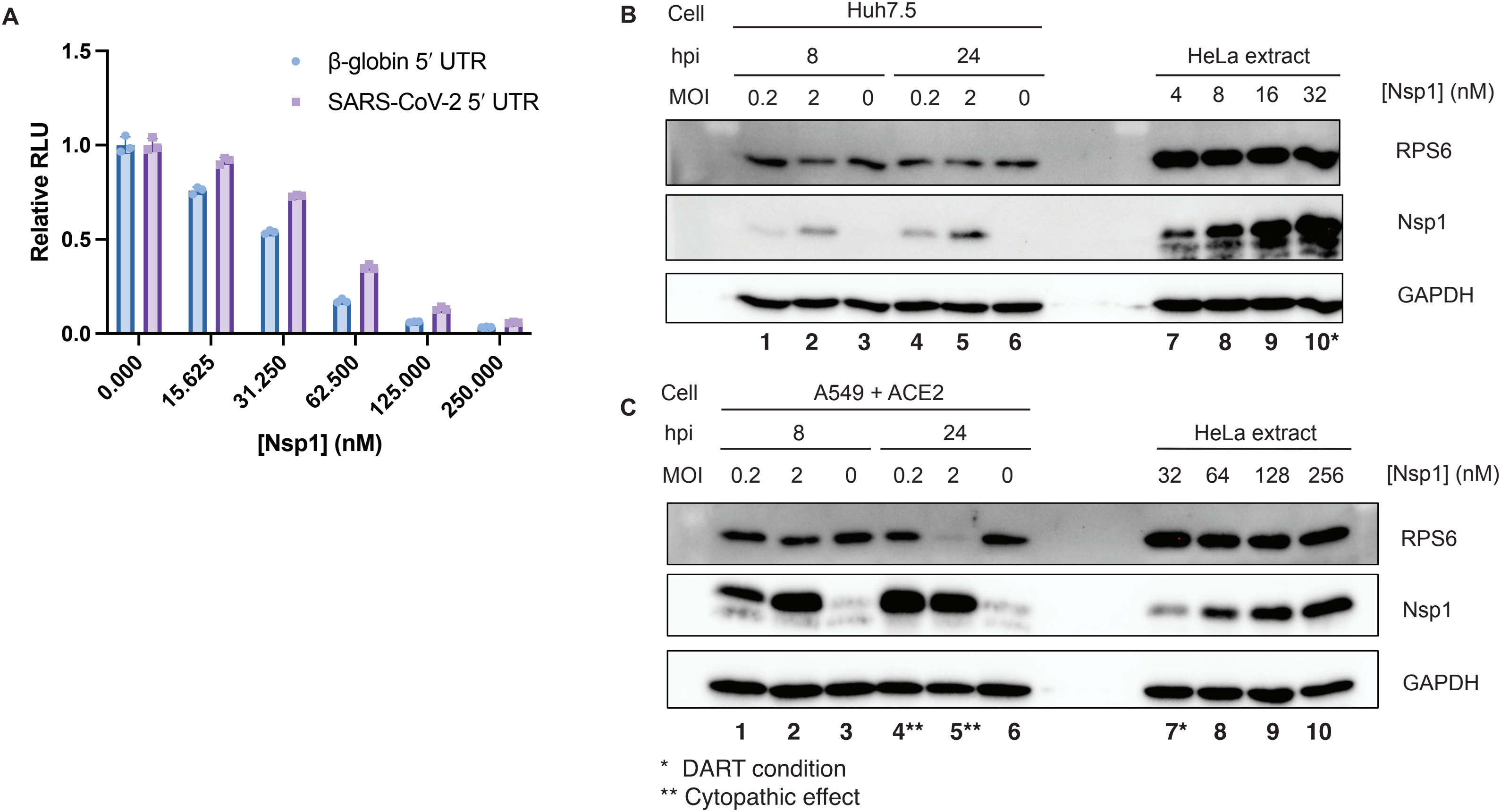
Selection of a physiologically relevant concentration of Nsp1 that shows transcript-selective translational repression, related to Figure 1. (A). In vitro translation reaction with HeLa cytoplasmic extract, Firefly Luciferase (Fluc) reporter mRNAs with human and viral 5′ UTRs and purified recombinant Nsp1 of varied concentrations. (B). Western blots of SARS-CoV-2 infected cell lysates in comparison with HeLa extract supplemented with purified recombinant Nsp1 of different concentrations. Huh7.5 cells (top panel) or A549 cells ectopically overexpressing ACE2 and TMPRSS2 (bottom panel) was infected with SARS-CoV-2 with MOI of 0.2 or 2 for up to 24 hours prior to cell lysis. For each extract, 10 μg total protein was loaded on the gels.

**Figure S2.**
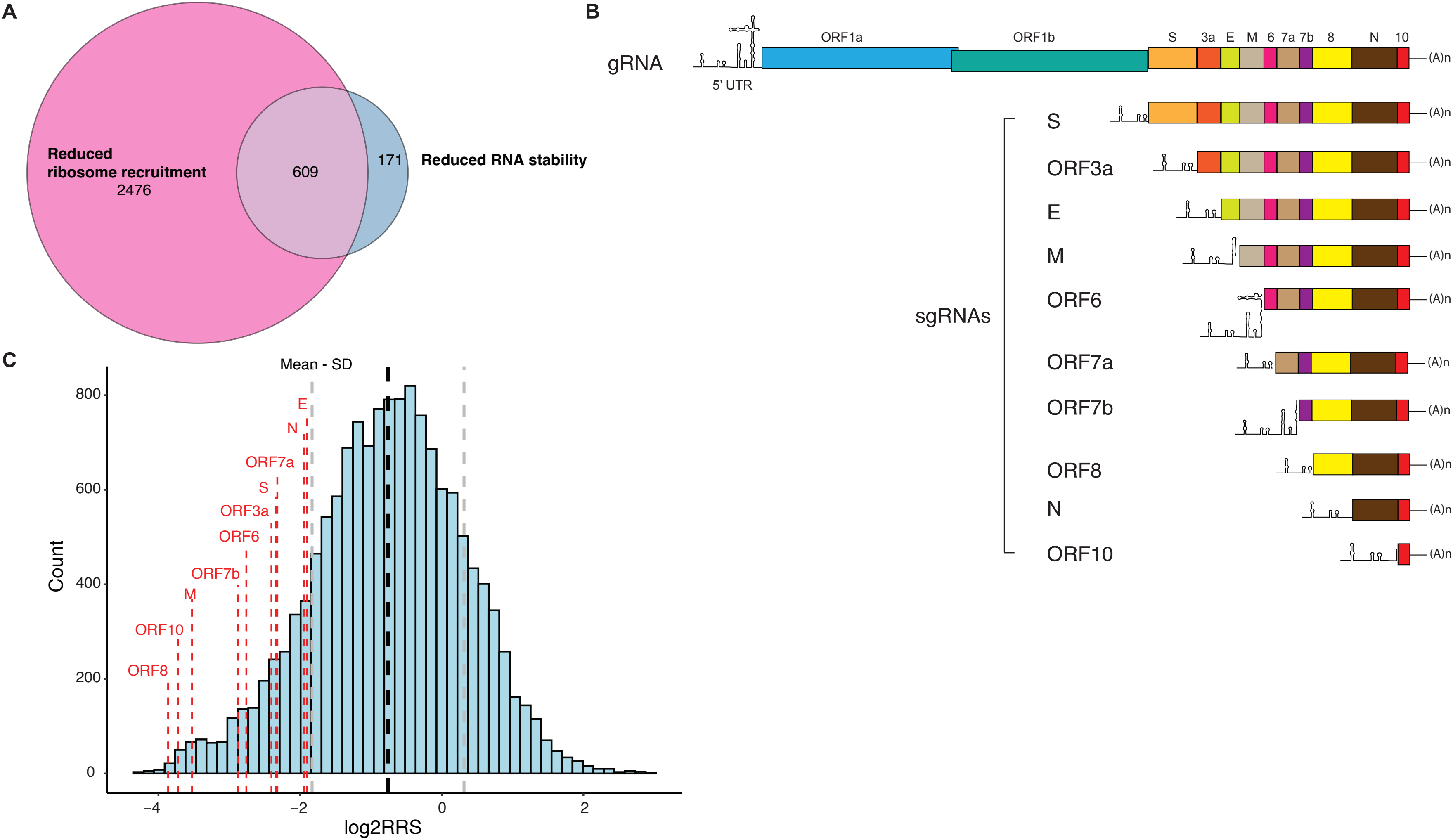
Additional information on ribosome recruitment and RNA stability of human and viral UTRs, related to Figure 2. (A). Euler diagram showing the Intersection of translationally repressed human 5′ UTRs in Figure 2B and destabilized UTRs in Figure 2C. (B and C) comparison of ribosome recruitment scores of human UTRs and UTRs from SARS-CoV-2 subgenomic RNAs.

**Figure S3.**
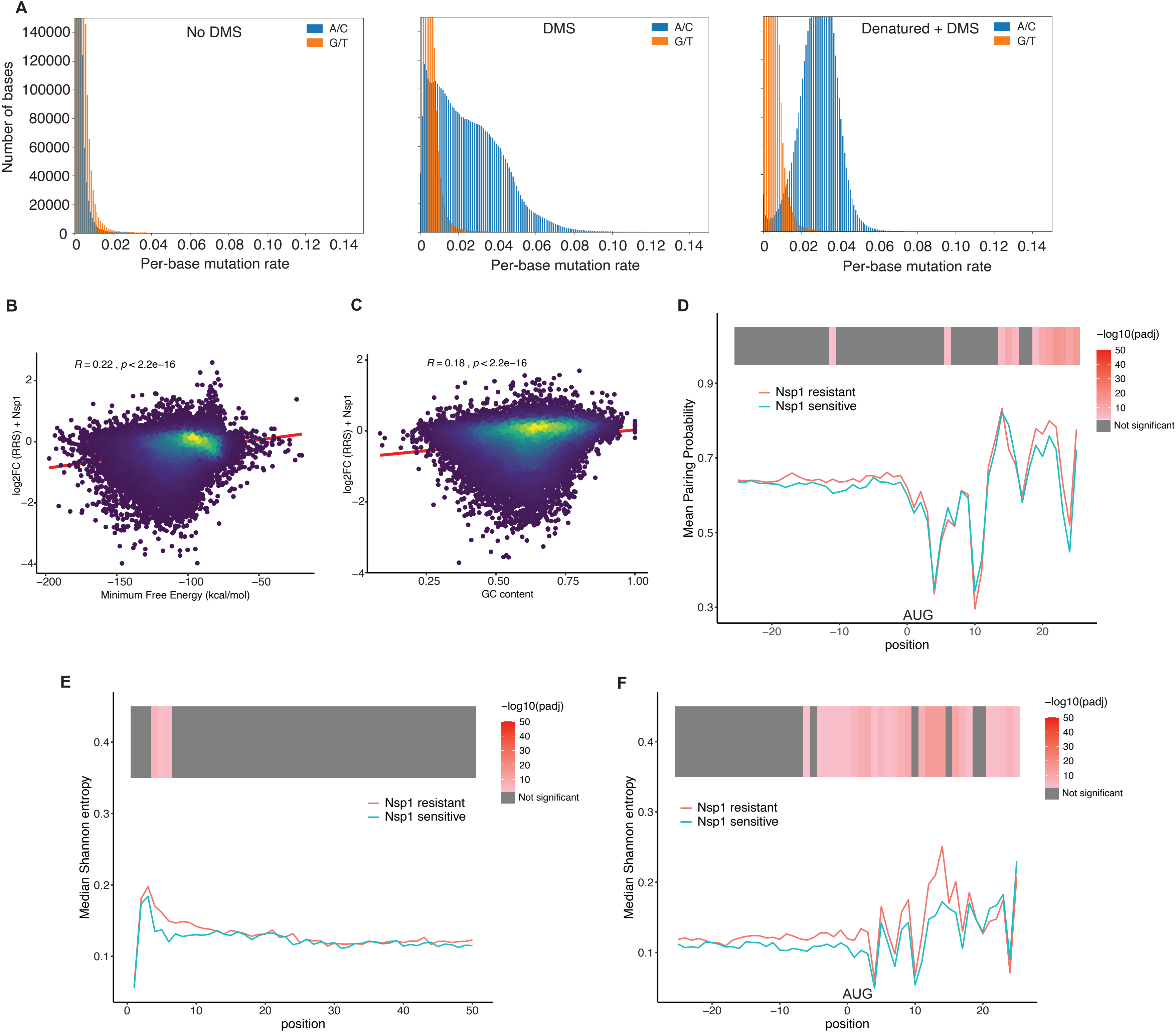
Quality control of DMS MaP-seq, and additional evidence that 5′ end nucleotide composition but not secondary structure is associated with Nsp1 sensitivity. (A). Distribution of per-base mutation rate across nucleotides in all sequences in the RNA nucleotide pool. Mutations are specific to A and C residues and are dependent on RNA folding. (B). Correlation between Nsp1-induced log2FoldChange in RRS vs. minimum free energy of 5′ UTR-containing oligonucleotides. (C). Correlation between Nsp1-induced log2FoldChange in RRS vs. 5′ UTR GC content. (D-F): DMS MaPseq-informed pairing probability and Shannon entropy comparison between Nsp1-sensitive UTRs (DEseq2 log2FC < -1 and padj < 0.01) and Nsp1-resistant UTRs (DEseq2 log2FC top 10%). Top horizontal bars show Benjamini-Hochberg adjusted Wilcoxon p-values. (D). AUG-proximal pairing probability; (E). 5′-proximal Shannon entropy; (F). AUG-proximal Shannon entropy.

**Figure S4.**
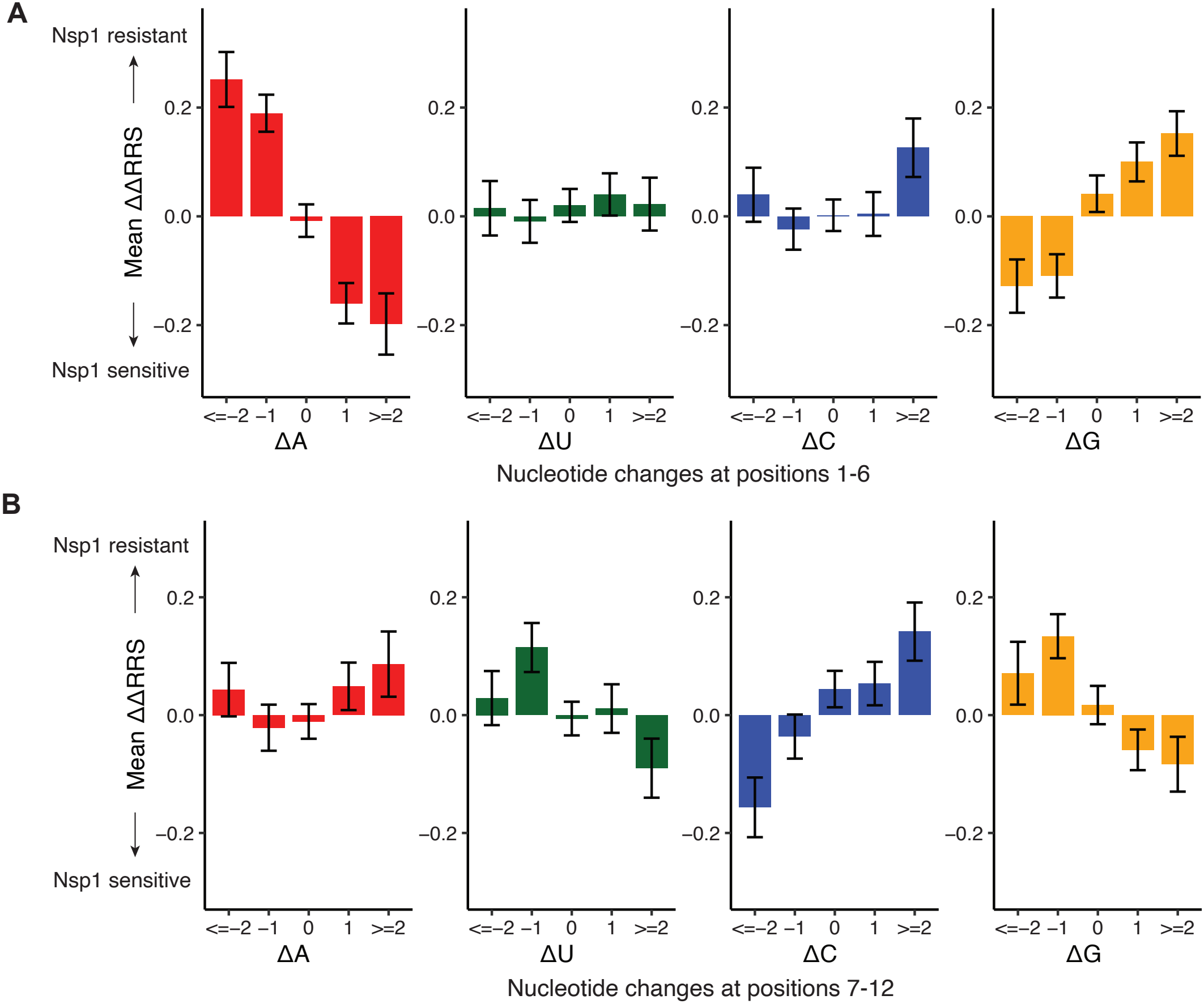
5′ proximal nucleotide composition associates with Nsp1 sensitivity, long UTRs only. Gain and lose of nucleotides in the first 6 positions (A) and positions 7-12 (B) between 5′ extension isoform pairs affect Nsp1 sensitivity, same as Figure 3I-J except that only scanning-competent long UTRs (≥ 80 nt) are included in this analysis.

**Figure S5.**
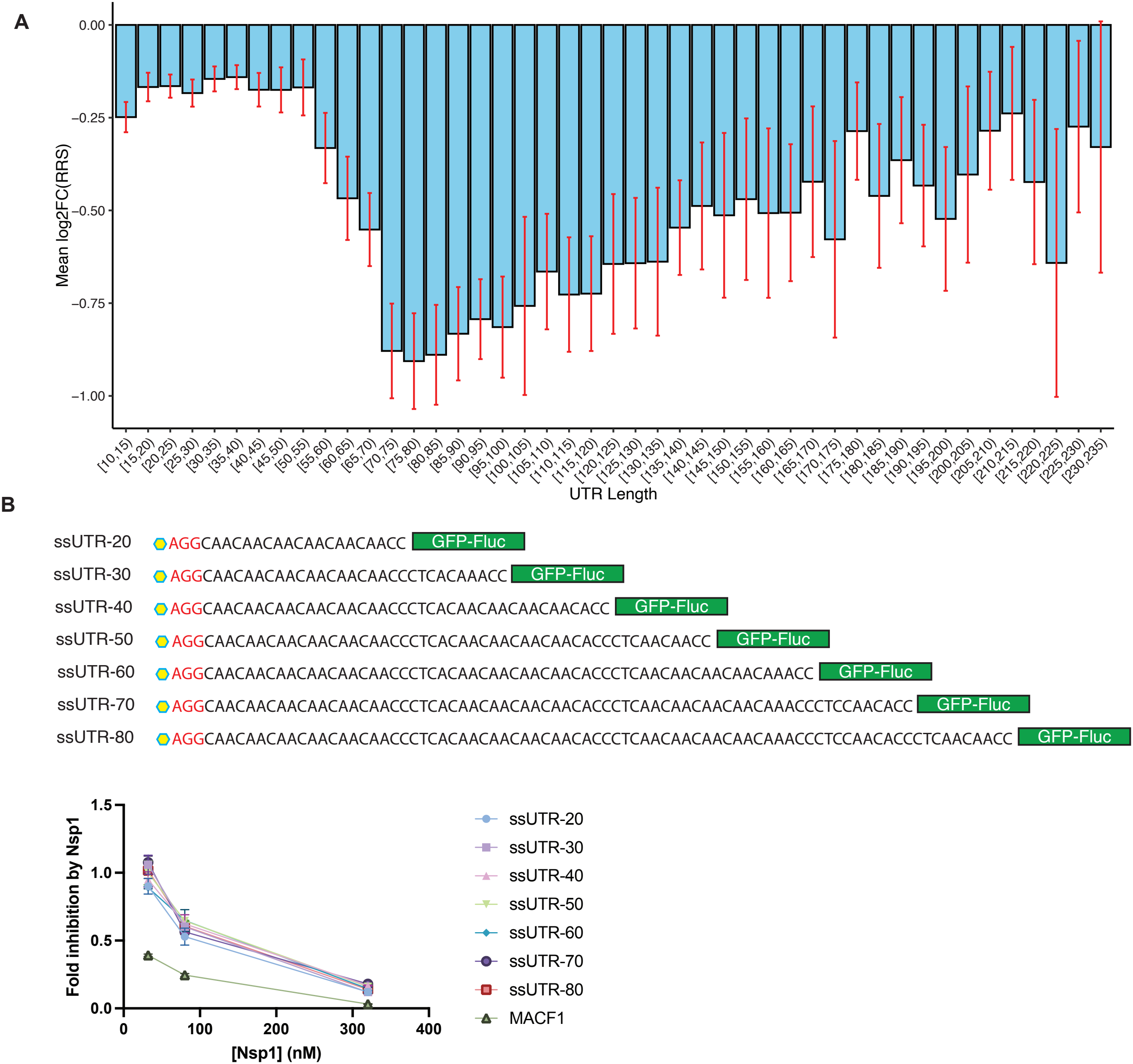
Additional evidence that 5′ UTR length indirectly affects Nsp1 sensitivity. (A) Changes in Nsp1 sensitivity with 5′ UTR length, same as Figure 4A except that selected RNA nucleotides contain endogenous coding sequences. (B). In vitro translation assays using Fluc reporter mRNAs with artificial single-stranded UTRs with varied length.

